# Some decisions are too deadly to learn

**DOI:** 10.64898/2026.11.27.769617

**Authors:** Özal Yıldırım

## Abstract

Escape from predators is among the most stereotyped behaviours of animals, and it is usually carried by short, dedicated circuits rather than learned policies. A classic argument holds that learning is too expensive when a single error is fatal. We tested this argument quantitatively in a physics simulation of an adult *Drosophila* body (NeuroMechFly) foraging while looming objects approached. Half of the objects struck the fly and half passed harmlessly within a few millimetres. A hard-wired reflex that took off when the object subtended 20° on the eye, with the 7 ms giant fiber latency measured in a whole-brain leaky integrate-and-fire model of the FlyWire connectome, escaped every striking object and took off for 94% of the harmless ones. Reinforcement learning (PPO) agents trained on the same encounters never beat this reflex. When death in the reward cost about one meal, as in common reward designs, the learner traded lives for food and collected only 9–54% of the reflex’s lifetime food. When death cost the future lifetime (100 meals), the learner reached 92–98% of the reflex by taking off for nearly every object, and it still died 4–18 times per run while learning. Only half of these learners rediscovered an object-triggered rule. The others left at random times, a solution that collapsed when the policy was read out deterministically. A state-dependent dynamic programme built from the measured threshold family predicts that hunger should raise the takeoff threshold only when fleeing leaves the fly in energy deficit. In the connectome model, sugar input did not change the probability or latency of giant fiber firing and only reduced spike counts for weak looming input. These results show why a fatal, information-poor decision is better left to a fixed reflex, and they give a testable prediction for hungry flies.

## Introduction

A fly on a fruit has a few tens of milliseconds to decide whether the dark shape growing on its eye is a predator. If it stays, it may die. If it leaves, it loses the meal and pays the energy of a takeoff. The fly solves this problem with a dedicated pathway. Looming-sensitive visual projection neurons (LPLC2 and LC4) converge on the giant fiber (GF, DNp01), and a single GF spike can trigger a fast takeoff (von Reyn et al., 2014; Ache et al., 2019). Flies with silenced giant fibers survive predation less often (Chai et al., 2025). The behaviour is fast and stereotyped, and its threshold is set by the wiring rather than by experience.

Why should such a decision be innate rather than learned? Bolles (1970) argued that defensive behaviour cannot be acquired by trial and error because predators do not give second chances. Theoretical work on the evolution of learning reaches a related conclusion. Learning pays when the environment changes within a lifetime but stays predictable over the timescale of a decision (Stephens, 1991), and learning carries fitness costs of its own (Mery & Kawecki, 2003). A recent model of fear acquisition found that learned fear is favoured when encounters are frequent and predators are not very dangerous, and that innate fear is favoured otherwise (Bishop et al., 2024). Zador (2019) made the broader point that much of animal competence is specified by the genome and only refined by learning.

These arguments are verbal or use abstract probabilities. The cost of learning is assumed rather than measured. Embodied simulations of the fly now allow a direct test. NeuroMechFly provides a physically simulated adult body (Wang-Chen et al., 2024), the FlyWire connectome provides the complete wiring of the adult brain (Dorkenwald et al., 2024; Schlegel et al., 2024), and a leaky integrate-and-fire model of this connectome reproduces sensorimotor transformations such as feeding initiation (Shiu et al., 2024). Reinforcement learning can train controllers for such bodies (Vaxenburg et al., 2025). We can therefore put a hard-wired reflex and a learning circuit into the same body, expose them to the same encounters, and count how many times each one dies.

Here we built a foraging-and-escape task in which half of the looming objects strike the fly and half pass harmlessly nearby. We compared a fixed reflex, whose latency comes from the connectome model, with reinforcement learning agents trained on the same task. We asked four questions. Can learning beat the reflex in lifetime food intake? How many deaths does learning cost? How does the answer depend on how the reward values death? Under which conditions should hunger change the escape threshold, and does the wiring itself let a feeding signal delay escape? The fourth question connects to a recent connectome study showing that looming input suppresses feeding motor output in the same brain model (Chen & Xi, 2025).

## Results

### An embodied escape task with striking and passing objects

A simulated adult fly foraged towards a sugar drop while a dark sphere (radius 1.6 mm) approached from a random direction at 50–90 mm/s (Figure 1a–c). Walking was produced by a frozen locomotion policy trained earlier in a curriculum of standing, walking, odour tracking and taste choice (see Methods). In each encounter the sphere either aimed at the fly’s head (real, striking object) or passed with a lateral miss distance of 4–8 mm (harmless object). The two kinds were equally frequent. A sphere that came within 2.3 mm of the thorax captured the fly.

**Figure 1.**
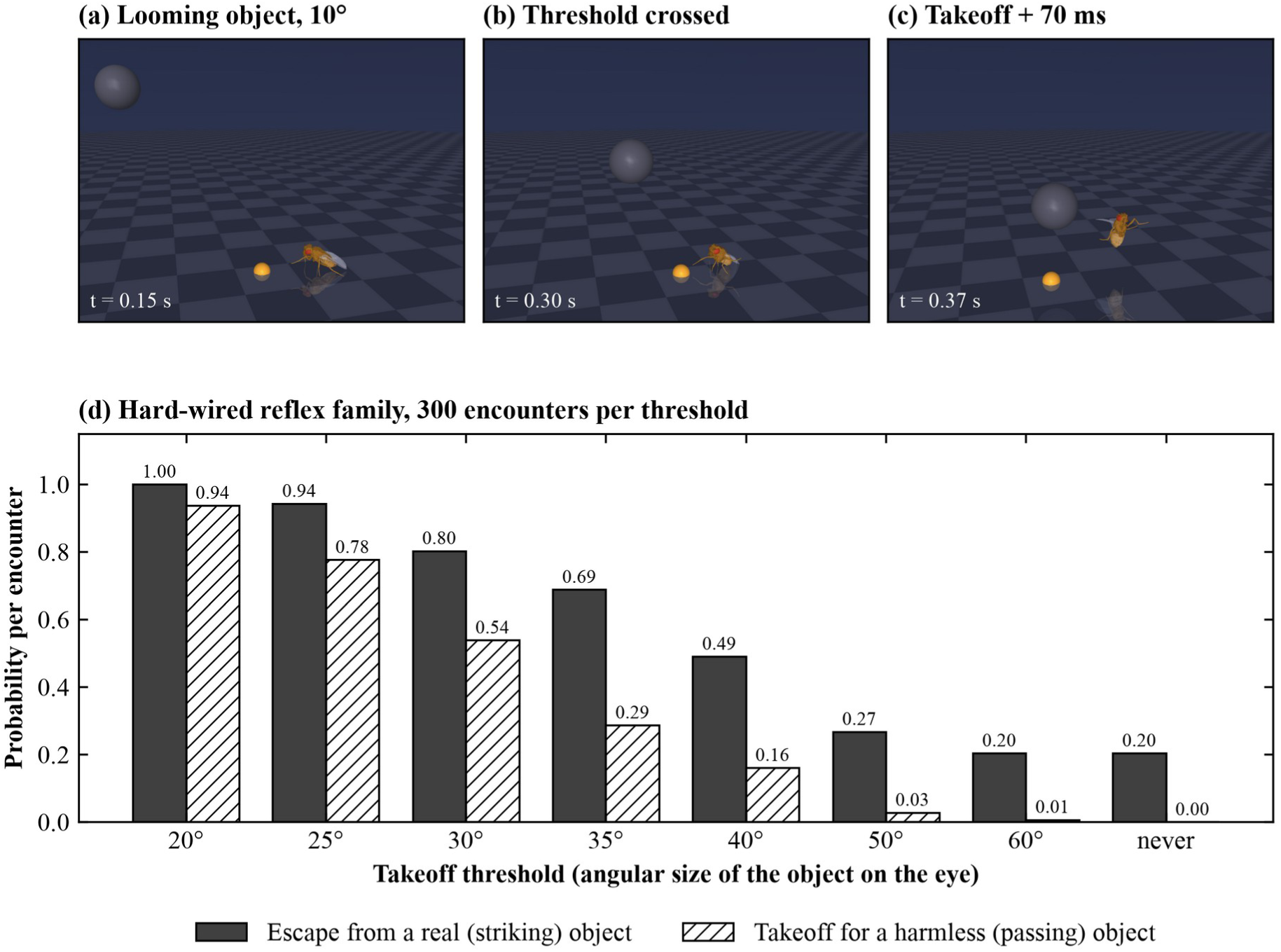
The escape task and the hard-wired reflex family. *Note.* (a–c) Frames from one encounter with a striking object: the object subtends 10° (a), crosses the 20° threshold (b), and the fly is airborne 70 ms after takeoff (c). Times are given from object onset. The orange sphere is the sugar drop. (d) Escape probability for striking objects (dark) and takeoff probability for harmless objects (hatched) for reflexes with different angular thresholds, each followed by the 7 ms giant fiber latency. The same 300 encounters (157 striking, 143 harmless) were used for every threshold. "Never" is a fly that does not take off.

The hard-wired reflex initiated a fixed takeoff programme 7 ms after the object’s angular size on the eye reached 20°. The 7 ms delay is the latency from LPLC2 activation to the first GF spike in the whole-brain model (7.1 and 7.8 ms for the two giant fibers). The 20° threshold is a modelling choice, and we therefore measured the whole family of thresholds in the same 300 encounters (Figure 1d). The 20° reflex escaped all 157 striking objects and took off for 93.7% of the harmless ones. Raising the threshold reduced false alarms but lost escapes faster. At 35° the fly escaped only 69% of striking objects while still taking off for 29% of harmless ones. A fly that never took off escaped 20% of striking objects, because it sometimes walked out of the object’s path. The two kinds of objects are nearly indistinguishable on the eye until the harmless one is close to passing. Any threshold that spares the meal on harmless encounters also lets real strikes through.

### A learner that prices death as one meal trades lives for food

The learning circuit was a small neural network trained with proximal policy optimisation (PPO; Schulman et al., 2017). Every 10 ms it received the angular size, expansion rate and direction of the object together with taste input from the legs, and it chose to wait or to take off. Takeoff started the same programme as the reflex. The circuit had no innate gate and could take off at any time. A takeoff without a real threat cost *B* units of the simulator reward, and we varied *B* from 10 to 100. We express all outcomes in meals, where one meal (*V* = 168.2 units) is the return of a fly that stays and feeds through a harmless encounter. In these units a false alarm cost *b* = 0, 0.12, 0.30 and 0.53 meals for *B* = 10, 30, 60 and 100.

In a common reward design, the one we used first, capture ends the episode with a penalty of 10 units. Death therefore cost at most about one meal, the same order as a false alarm. With this reward the learner learned to suppress takeoffs as *B* grew (Figure 2, hatched bars). At *B* = 100 its escape probability fell to 0.77 and its false alarm probability to 0.73. It died 104–141 times per run during training. We scored strategies by lifetime food, the expected number of meals collected over a life of *L* encounters when each capture ends the life (see Methods). For *L* = 100 the reflex collected 48.1 meals at *B* = 100 and the trained learner 4.4. Across all costs the learner reached only 9–54% of the reflex (Table 1). The reflex was the best strategy at every cost and every lifespan we examined (Figure S1). The risk-taking was not a property of learning as such. It followed from a reward that valued a life like a single meal.

**Figure 2.**
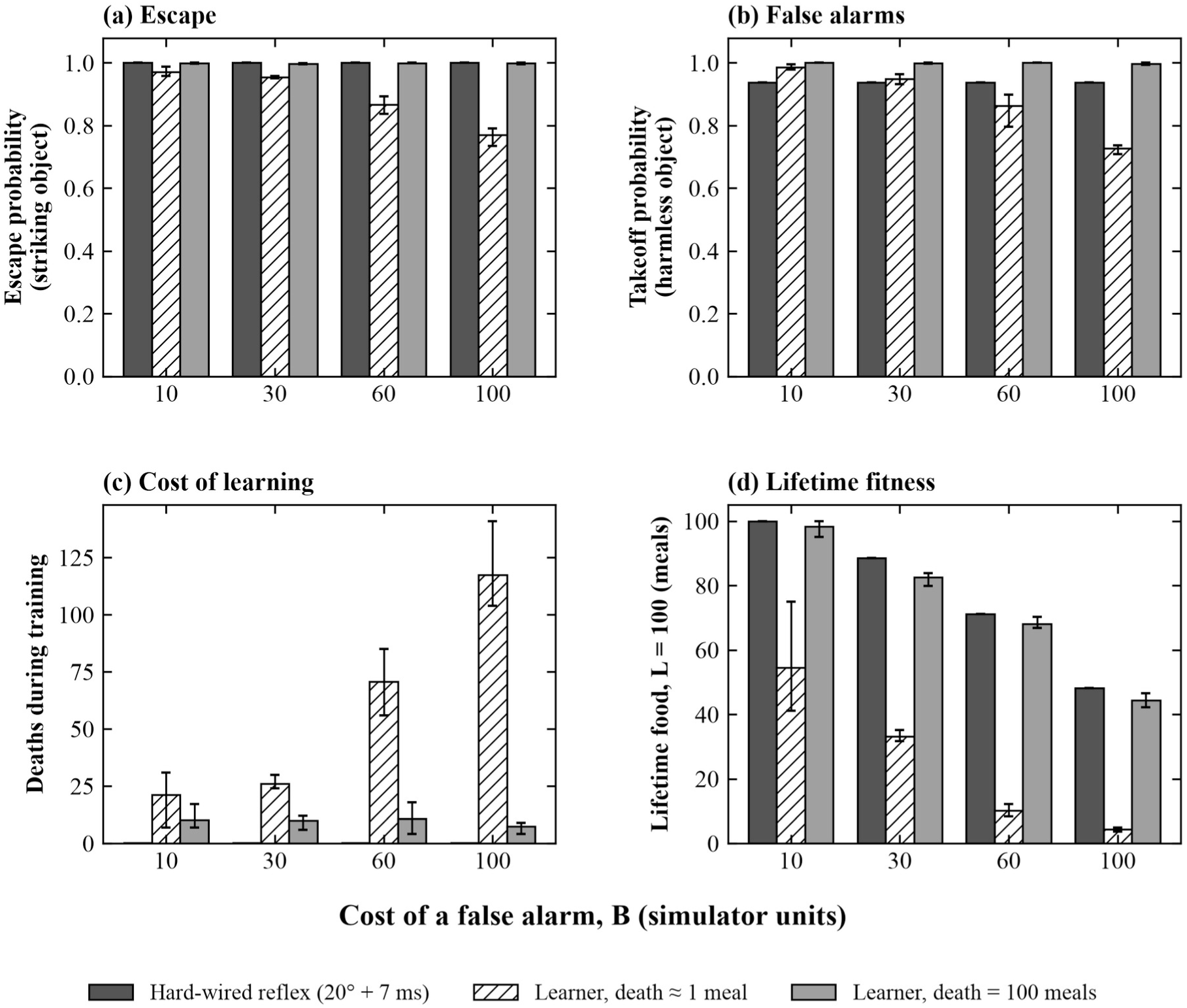
Learning circuits compared with the hard-wired reflex across false alarm costs. *Note.* (a) Escape probability for striking objects and (b) takeoff probability for harmless objects over the last 1000 training encounters. (c) Deaths on striking objects during training (100,000 decision steps per run). (d) Lifetime food for a life of 100 encounters, in meals. Dark: hard-wired reflex (300 encounters). Hatched: PPO learner whose reward priced capture at about one meal. Grey: learner whose reward priced capture at 100 meals. Bars show the mean of three seeds and error bars the range.

**Table 1.** Escape, false alarms, deaths during training and lifetime food for the reflex and the learning circuits.

| Cost and strategy | Escape | False alarm | Deaths in training | Lifetime food, *L* = 100 |
|---|---|---|---|---|
| ***B* = 10 (*b* = 0.00)** |  |  |  |  |
| Hard-wired reflex | 1.000 | 0.937 | 0 | 100.0 |
| Learner, death ≈ 1 meal | 0.971 | 0.986 | 21.3 (7–31) | 54.5 (41.1–74.9) |
| Learner, death = 100 meals | 0.999 | 1.000 | 10.3 (7–17) | 98.4 (95.2–100.0) |
| ***B* = 30 (*b* = 0.12)** |  |  |  |  |
| Hard-wired reflex | 1.000 | 0.937 | 0 | 88.5 |
| Learner, death ≈ 1 meal | 0.955 | 0.948 | 26.0 (24–30) | 33.2 (31.7–35.1) |
| Learner, death = 100 meals | 0.997 | 0.999 | 10.0 (6–12) | 82.5 (79.8–83.9) |
| ***B* = 60 (*b* = 0.30)** |  |  |  |  |
| Hard-wired reflex | 1.000 | 0.937 | 0 | 71.2 |
| Learner, death ≈ 1 meal | 0.867 | 0.863 | 70.7 (56–85) | 10.1 (8.4–12.1) |
| Learner, death = 100 meals | 0.999 | 1.000 | 10.7 (4–18) | 68.0 (66.9–70.3) |
| ***B* = 100 (*b* = 0.53)** |  |  |  |  |
| Hard-wired reflex | 1.000 | 0.937 | 0 | 48.1 |
| Learner, death ≈ 1 meal | 0.770 | 0.726 | 117.3 (104–141) | 4.4 (3.6–4.9) |
| Learner, death = 10 meals | 0.994 | 0.994 | 8.0 (4–11) | 40.6 (36.8–46.5) |
| Learner, death = 100 meals | 0.998 | 0.998 | 7.3 (4–9) | 44.4 (42.3–46.5) |

*Note. B* is the cost of a takeoff without a real threat in simulator units and *b* the same cost in meals. Escape and false alarm are probabilities per encounter (learners: last 1000 training encounters, mean of three seeds). Deaths and lifetime food are means with the range over three seeds in parentheses. Lifetime food is the expected number of meals in a life of 100 encounters.

### With death priced as the lost future, learning approaches the reflex but does not pass it

We then repriced capture as the loss of the remaining life. A capture on a striking object cost *K* = 100 meals, and all rewards were expressed in meals so that the policy gradient was not dominated by the value loss. With this reward the learner no longer gambled (Figure 2, grey bars). Its escape probability over the last 1000 training encounters was 0.996–1.000, and it took off for 0.994–1.000 of the harmless objects. Averaged over seeds, the learner took off for nearly every object, slightly more often than the reflex (0.937). Its lifetime food reached 92–98% of the reflex at the four costs (Table 1). The remaining gap comes from the extra false alarms and from residual deaths.

The learner paid for its competence. Each run of 100,000 decision steps (6845–11464 encounters) cost 4–18 deaths, against none for the reflex. The number of deaths did not grow with *B*. A tenfold smaller death cost (*K* = 10) at *B* = 100 gave almost the same policy, with escape 0.994, false alarms 0.994, 4–11 deaths per run and 40.6 meals at *L* = 100 (Table 1). Once death is priced above a few meals, the result no longer depends on the exact price.

Similar averages hid two different solutions. We read out the learned takeoff probability per 10 ms step along 20 of the reflex’s encounters (Table S1). Six of the twelve learners with *K* = 100, and all three with *K* = 10, had learned a reactive rule. Their takeoff probability was below 0.01 per step while no object was visible and reached 0.99 or more as the object loomed, a learned version of the reflex. The other six took off with a probability of 0.04–0.12 per step whether or not an object was visible. They left at a random moment, usually before the object arrived. This is a cheap solution when false alarms cost little, and all of these learners had been trained with *B* ≤ 60. The difference became visible when we evaluated each learner greedily, always choosing the more probable action, on the reflex’s 300 encounters. Reactive learners kept 73–100% of the reflex’s lifetime food. Random leavers rarely took off under the greedy readout and kept 1–24%. No learner did better than the reflex in either evaluation. At *B* = 10, where a false alarm costs nothing, taking off for every object tied with the reflex.

### Deaths during learning come from exploration and from attempts to save meals

The training curves show where the deaths occurred (Figure 3). All learners began with a policy that took off for nearly every object, because an untrained network that takes off at any 10 ms step almost always leaves before a strike. The learner with the cheap death price kept this policy for most of training and then, in the last tenth of training, began to wait for objects in order to save meals. Escape probability dropped from 1.00 to below 0.90 within a few hundred encounters, and about a hundred deaths followed in each run. The learner with the full death price never made this move. Its deaths were scattered through training and came from exploratory waits by the stochastic policy. The reflex needs no exploration, so it pays neither cost.

**Figure 3.**
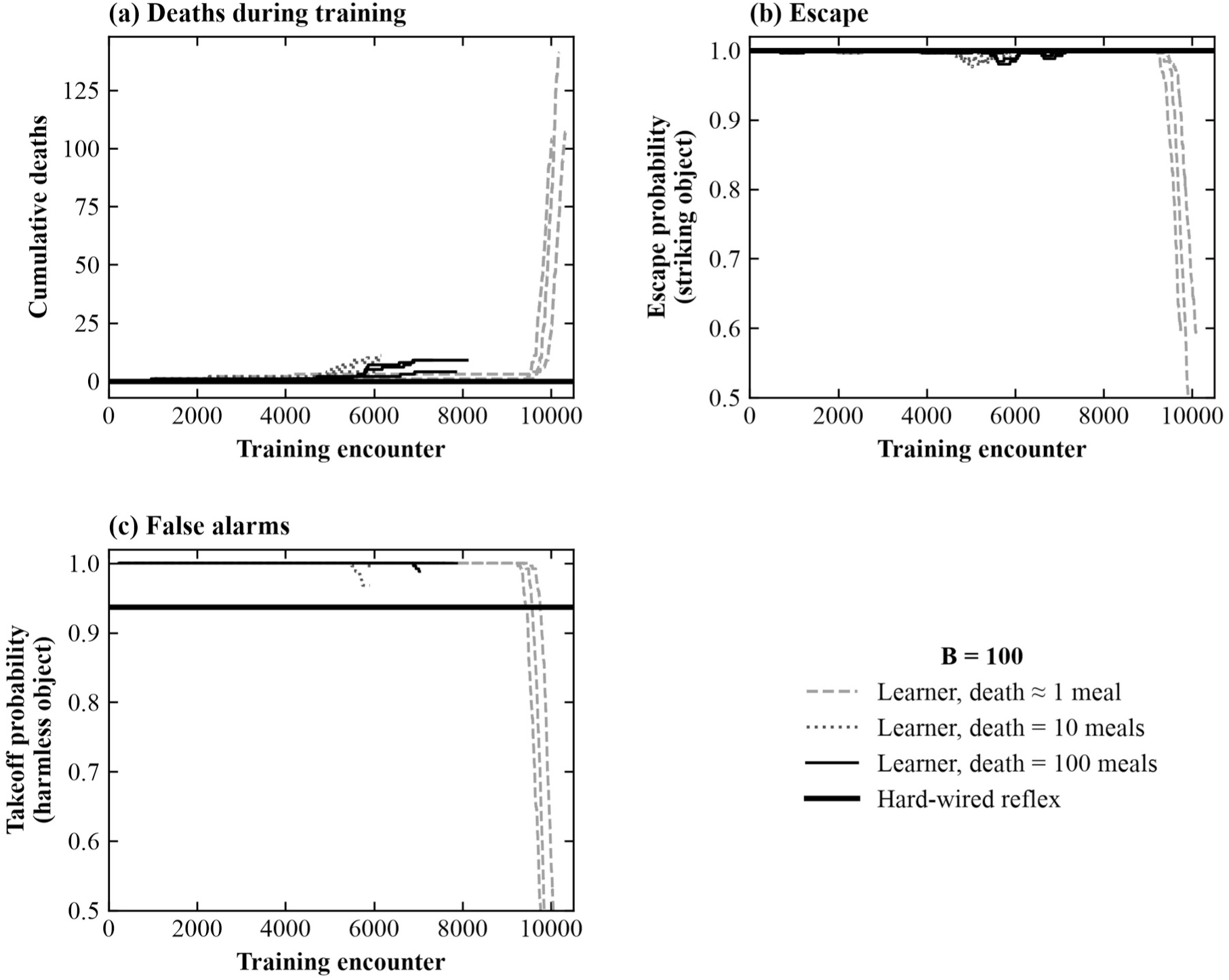
Learning dynamics at the highest false alarm cost (B = 100) *Note.* (a) Cumulative deaths on striking objects during training. (b) Running escape probability for striking objects and (c) running takeoff probability for harmless objects, each a moving average over 251 encounters of that kind. Three seeds per learner. The thick line is the hard-wired reflex.

### Hunger should raise the threshold only when fleeing starves the fly

Hungry animals take more risks, and a hungry fly may be expected to stay on food longer. We asked when such a change is adaptive, using the measured threshold family (Figure 1d) as the set of available reflexes. In a state-dependent dynamic programme (Houston et al., 1993), the fly spent 10 energy units per encounter, gained a 20-unit meal if it stayed and survived, and gained a reduced meal 20(1 − *b*) if it took off. It starved at zero energy, its reserve was capped at 50 units, and it chose the threshold that maximised the probability of surviving 100 encounters.

For false alarm costs up to *b* = 0.52 the 20° threshold was optimal at every energy level (Figure 4a). In this range a takeoff still leaves a positive energy balance, so hunger cannot make the meal worth a risk of death. Above this point the optimal threshold rose with hunger. At *b* = 0.53 a well-fed fly used 20°. Below a reserve of 2.3 encounters it switched to 25°, below 0.45 encounters to 35°, and below 0.15 encounters it stopped taking off altogether. This state-dependent rule kept 47% of flies alive for 100 encounters against 11% for the best fixed threshold, which was again 20° (Figure 4c). The boundary follows from the energy budget. Hunger matters only when a takeoff turns the energy balance negative, that is when 20(1 − *b*) < 10 (with integer energy units the boundary falls at *b* ≈ 0.53). The same argument moves the boundary to *b* = 0.67 for a 30-unit meal and to *b* = 0.33 for a 15-unit meal. The programme agreed with both cases. With 30-unit meals hunger had no effect at *b* = 0.53. With 15-unit meals the optimal threshold at *b* = 0.53 rose to 35° over most of the energy range, but almost no fly survived 100 encounters under any rule. The model predicts that hunger should raise the looming threshold gradually and late, and only for flies whose takeoffs cost most of a meal.

**Figure 4.**
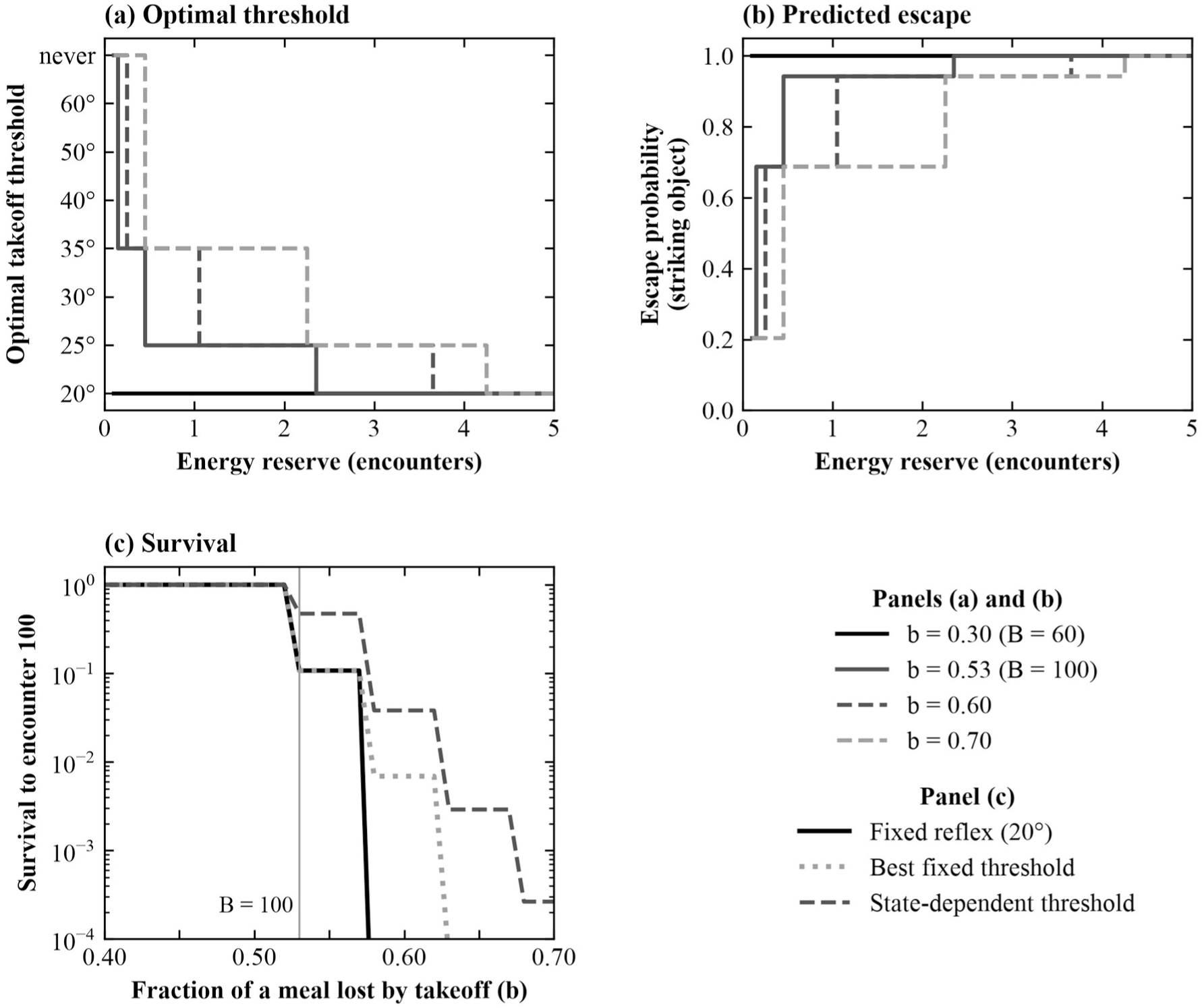
Optimal escape threshold as a function of energy reserve. *Note.* (a) Optimal takeoff threshold chosen by dynamic programming from the measured reflex family, as a function of energy reserve (in encounters of metabolism), for four values of the meal fraction *b* lost by a takeoff. (b) Escape probability for striking objects implied by the optimal threshold. (c) Probability of surviving 100 encounters for the fixed 20° reflex, the best fixed threshold and the state-dependent threshold. Values of *b* above 0.53 extrapolate the energetic cost beyond the simulated range.

### In the connectome model, sugar input does not delay giant fiber firing

If hunger changes escape, does the wiring provide a route? We tested both directions of the conflict in the whole-brain leaky integrate-and-fire model of the FlyWire connectome (Shiu et al., 2024). With saturating inputs (all 32 sugar gustatory receptor neurons or all 210 LPLC2 neurons at 100 Hz, 20 trials of 1 s), sugar drove the proboscis motor neuron MN9 at 51 Hz. Adding LPLC2 input silenced MN9 (0.1 Hz) and left the giant fibers unchanged (138 Hz with sugar, 138 Hz without, first spike at 7–9 ms) (Figure 5a). Bitter input combined with LPLC2 gave the same GF rate. This reproduces the suppression of feeding by looming reported by Chen and Xi (2025) in the same model.

**Figure 5.**
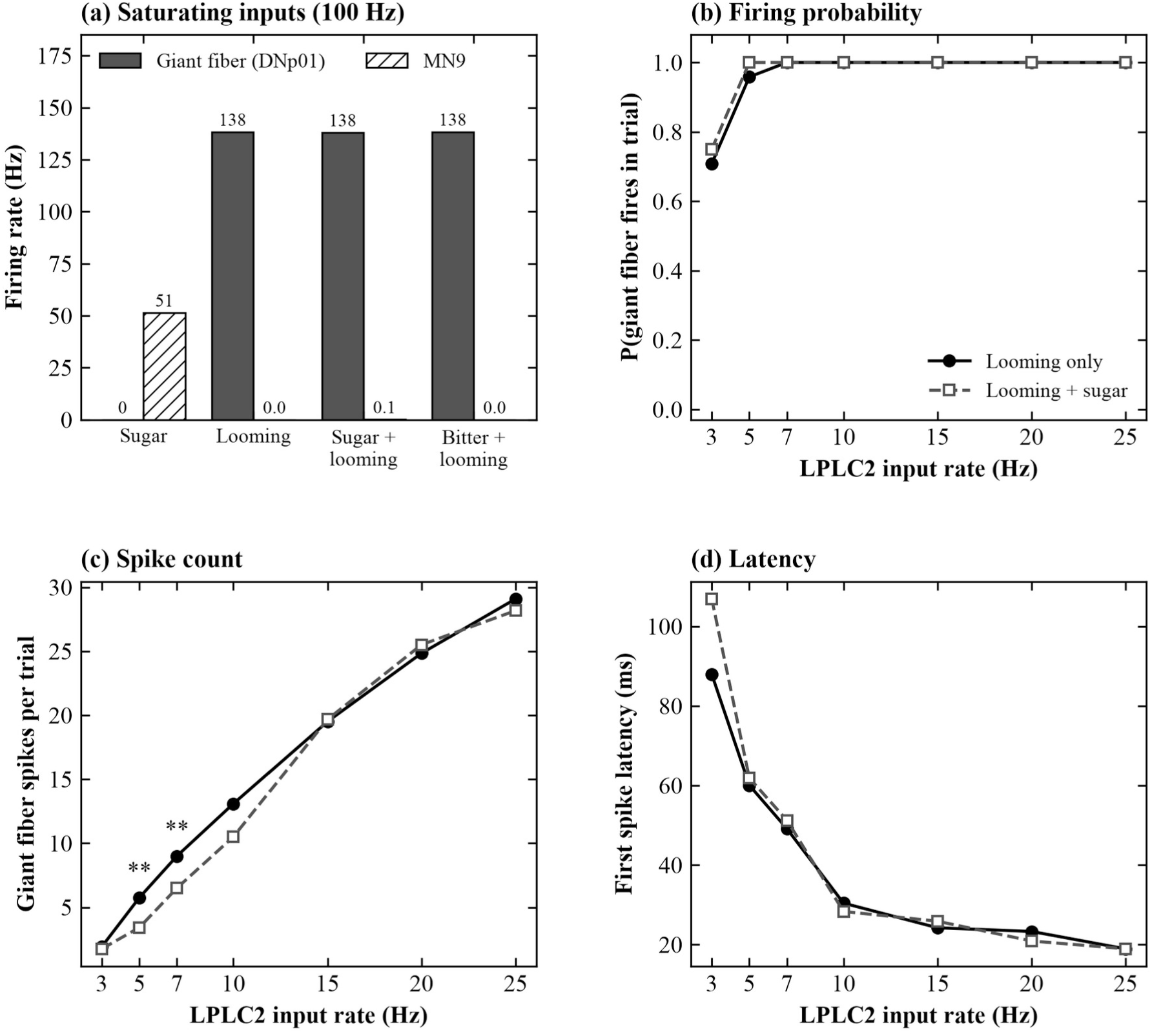
Interaction of sugar and looming input in the whole-brain connectome model. *Note.* (a) Firing rates of the giant fibers (DNp01, dark) and the proboscis motor neurons (MN9, hatched) with saturating Poisson input (100 Hz) to sugar receptor neurons, LPLC2 neurons, or both, and a bitter control. Mean of the two neurons of each type, 20 trials of 1 s. (b) Probability that a giant fiber fired in a 200 ms trial, (c) giant fiber spikes per trial (sum of both neurons) and (d) median first spike latency, as a function of the LPLC2 input rate, without (filled) and with (open) sugar input at 100 Hz. Twelve trials per condition. ** *p* < .01, Mann–Whitney *U* test.

Saturating input could mask an effect of sugar on the giant fiber. We therefore lowered the LPLC2 rate into the threshold region (3–25 Hz, 12 trials of 200 ms per condition) and compared looming alone with looming plus sugar at 100 Hz (Figure 5b–d, Table 2). Sugar did not change the probability that a giant fiber fired at any rate. At 3 Hz it fired in 71% of trials without sugar and 75% with sugar. It did not change the first spike latency (all *p* > .3). Sugar reduced the number of GF spikes per trial for weak input, by 41% at 5 Hz (*p* = .005) and 28% at 7 Hz (*p* = .003). Both differences survived Bonferroni correction for seven rates. There was no difference at 15 Hz or above. Because a single, early GF spike is enough to trigger takeoff (von Reyn et al., 2014), a reduced spike count with unchanged onset is unlikely to delay escape. In the static wiring, escape takes precedence over feeding and feeding does not hold escape back. A hunger-dependent threshold, if it exists, would need a state signal that this model does not contain, such as neuromodulation.

**Table 2.** Giant fiber response to weak looming input with and without sugar input in the connectome model.

| LPLC2 rate (Hz) | P(fire), without / with sugar | Spikes per trial, without / with | Change (%) | *p* (spikes) | First spike (ms), without / with | *p* (latency) |
|---|---|---|---|---|---|---|
| 3 | 0.71 / 0.75 | 1.9 / 1.8 | −9 | 1.000 | 67.8 / 60.1 | .878 |
| 5 | 0.96 / 1.00 | 5.8 / 3.4 | −41 | .005* | 34.0 / 34.0 | .773 |
| 7 | 1.00 / 1.00 | 9.0 / 6.5 | −28 | .003* | 31.6 / 31.4 | 1.000 |
| 10 | 1.00 / 1.00 | 13.1 / 10.5 | −20 | .070 | 27.6 / 26.3 | .312 |
| 15 | 1.00 / 1.00 | 19.5 / 19.7 | +1 | .954 | 20.8 / 22.6 | .356 |
| 20 | 1.00 / 1.00 | 24.8 / 25.5 | +3 | .540 | 20.2 / 16.8 | .341 |
| 25 | 1.00 / 1.00 | 29.1 / 28.2 | −3 | .267 | 14.6 / 14.9 | .644 |

*Note.* Twelve trials of 200 ms per condition. P(fire) is the fraction of trials in which a giant fiber fired at least once, averaged over the two giant fibers. Spikes are summed over both giant fibers. Two-sided Mann–Whitney *U* tests on per-trial spike counts and first spike times. \* significant after Bonferroni correction for seven rates (*p* < .007).

## Discussion

A fixed looming reflex matched or outperformed reinforcement learning in every condition we tested. It was matched only when false alarms cost nothing. The reflex collected the most food over a lifetime, and it never died. A learner that valued life correctly could only approach the reflex, and it paid with deaths on the way. The reason lies in the information available at the moment of the decision. A striking object and a harmless one look the same until the harmless one is about to pass, so there is no early cue that would allow the learner to save meals without losing lives. The 20° reflex sits at the cheap end of this trade-off, and the learner rediscovered the same corner from the cautious side.

The value placed on death in the reward decided the behaviour of the learner. With a penalty of the order of one meal, PPO found that waiting saved more food than it cost, and the trained circuit died in up to 14% of encounters at the highest false alarm cost. This is a familiar failure of reward design in reinforcement learning. In biology it corresponds to an organism that does not know what it will lose by dying, and only evolution can provide that information. A reflex encodes the price of death implicitly, because selection has already removed the lineages that set the threshold too high. This view fits the argument of Bolles (1970) and the theoretical result that innate fear is favoured when predators are dangerous (Bishop et al., 2024). Our contribution is to measure the cost in an embodied model rather than to assume it. Even with a correct price, learning was not free. The deaths came from exploration, which any trial-and-error learner needs, and from the period before the policy settled. Four to eighteen deaths per hundred thousand decisions may seem few, but a real fly cannot die even once and still pass on what it learned. The per-run death counts in our simulations are therefore lower bounds on the cost of learning for an individual. Within one lifetime, a fly that started from the untrained policy matched the reflex only because untrained PPO happened to take off early. A learner that started by waiting would have been exposed to strikes from its first encounters. The innate component that made learning safe here was the initial bias towards fleeing. The learners also did not reliably find the reflex rule. When false alarms were cheap, half of them settled on leaving at random times, which works on average but has nothing to do with the object. The object-triggered rule appeared in every run only when false alarms were expensive.

The dynamic programme gives a specific prediction for hungry flies. Hunger should raise the looming threshold only when a takeoff leaves the fly in energy deficit, and then gradually, first to a slightly higher angle and only at the edge of starvation to no escape. This is an instance of the general trade-off between gaining energy and avoiding predation (Lima & Dill, 1990; Houston et al., 1993), applied to a threshold family measured in an embodied model. In larval zebrafish, feeding state shifts the size boundary between approach and avoidance of moving visual stimuli (Filosa et al., 2016), and hunger suppresses competing innate drives in mice (Burnett et al., 2016; Padilla et al., 2016). Repeated looming stimuli disperse flies from food and delay their return (Gibson et al., 2015). We are not aware of a direct test of the looming threshold of adult flies as a function of hunger. Measuring the angular size at takeoff in flies starved for different times would test the prediction. A reduced escape rate could also reflect decline of the escape motor pathway, which is vulnerable to ageing (Gaitanidis et al., 2025). The two explanations make different predictions. An adaptive change should shift the threshold angle and leave takeoff performance intact, whereas a failing motor pathway should reduce takeoff success without changing the threshold.

The connectome model supports the view that the wiring alone gives escape priority. Looming input silenced the feeding motor neuron, as reported by Chen and Xi (2025), and sugar input did not delay or prevent giant fiber firing. The small reduction of GF spike counts for weak looming input suggests weak inhibitory paths from the gustatory system, but its behavioural effect should be small because the first spike sets the takeoff. If flies do take more risks when hungry, the source is likely a state signal outside the static wiring. Neuromodulators whose levels change with nutritional state are candidates, and none of them are part of the leaky integrate-and-fire model.

Several simplifications limit these conclusions. The takeoff was a scripted programme with external forces rather than an aerodynamic flight model, and capture was a geometric criterion. The 20° threshold was chosen rather than derived from the connectome, although the full threshold family was measured. The learner observed four visual variables and two taste signals, and a richer input such as the full compound eye might allow discrimination that our input does not. We trained one algorithm (PPO) with three seeds per condition. We scored the learners on their stochastic policy, which is the policy PPO optimises, and report a greedy readout separately (Table S1). The energetic parameters of the dynamic programme are assumptions, and we reported how the hunger boundary moves when the meal size changes. The brain model has no neuromodulation, no plasticity and saturating firing rates, so it can show what the wiring permits but not what a hungry fly does. Finally, our lifetime fitness counts meals and ignores reproduction.

In summary, a decision that is fatal when wrong and that must be made before the evidence is clear is better left to a fixed reflex. Learning in the same body and on the same task can at best match the reflex, it needs a reward that prices death correctly, and it pays for its competence in lives. Embodied connectome models make such arguments measurable, and they give testable predictions for how internal state should and should not change innate behaviour.

## Methods

### Body model and physics

We used the adult *Drosophila* body of NeuroMechFly v2 (Wang-Chen et al., 2024) with its simplified collision meshes, simulated in MuJoCo 3.3.7 (Todorov et al., 2012) with a physics time step of 0.2 ms and a control step of 10 ms. The body had 42 actuated leg joints and adhesion at the six tarsi. The full controller observed 112 variables (joint angles and velocities, body orientation and velocity, height, tarsal contacts, a 10 Hz rhythm signal, two odour channels, two taste channels and four visual variables for the looming object) and produced 49 actions (joint offsets, adhesion and a takeoff command). Locomotion and foraging were produced by a soft actor-critic policy (Haarnoja et al., 2018) trained in a curriculum of standing, walking, odour tracking and taste choice. In the taste stage the reward was the MN9 firing rate of the brain model for the tasted substance, normalised to sugar (sugar 102.8 Hz). This policy was frozen in all experiments reported here, acted stochastically, and did not see the looming object.

### Encounter task

Each episode lasted up to 4 s and contained one encounter. A sugar drop (radius 0.6 mm) was placed 6–12 mm from the fly. At a random onset time between 0.2 and 1.8 s, a sphere of radius 1.6 mm appeared 28 mm from its aim point and moved towards it at 50–90 mm/s, at an elevation of 15–45° and a random azimuth. The aim point was the head position at onset. For harmless objects it was displaced by 4–8 mm perpendicular to the path. Striking and harmless objects were equally likely. The fly was captured when the sphere centre came within 2.3 mm of the thorax. The visual input was the angular size 2 arctan(*R*/*d*) of the sphere at distance *d* from the head, its rate of change and its direction relative to the body. A takeoff started a fixed programme: middle leg extension for 20 ms, wing flapping at 60 Hz, release of adhesion and, from 12 ms, an external force of 1.1 body weights upwards plus 0.35 body weights horizontally away from the object, with linear and angular damping. The programme contains no aerodynamics. A takeoff episode ended when the object had passed or 0.4 s after takeoff.

### Hard-wired reflex

The reflex took off 7 ms after the angular size first reached the threshold. The latency was taken from the whole-brain model, in which 100 Hz Poisson input to all 210 LPLC2 neurons evoked the first giant fiber spike after a median of 7.1 and 7.8 ms in the two giant fibers. The default threshold was 20°. Thresholds of 25, 30, 35, 40, 50 and 60° and a fly that never took off were measured on the same 300 encounters (random seeds 4242 to 4541).

### Learning circuit and rewards

The learning circuit was a PPO agent (Schulman et al., 2017; Stable-Baselines3 2.9.2, Raffin et al., 2021) with a multilayer perceptron of two hidden layers of 64 units. It observed the four visual variables and the two taste channels, and it chose every 10 ms between waiting and taking off. It had no innate gate and could take off whether or not an object was visible. Training used four parallel environments, 512 steps per environment and update, a minibatch of 512, 10 epochs, learning rate 3 × 10^−4^, discount 0.99, generalised advantage estimation with λ = 0.95 and entropy coefficient 0.05, for 100,000 decision steps. Episodes were truncated when the object had passed. We trained three seeds for each condition.

The environment reward was a per-step posture and foraging reward (about 0.4 per step while standing and feeding), a penalty of 2 at takeoff, and, after a successful takeoff, a credit equal to the discounted posture reward of the remaining episode. A takeoff without a real threat cost *B* in total. In the original reward, capture cost 10 and ended the episode, which removed the remaining posture reward. A capture therefore cost at most about one meal. In the corrected reward, capture on a striking object cost *K*·*V*, with *V* = 168.2 the mean return of a never-takeoff fly that fed through a harmless encounter and *K* the number of remaining encounters (*K* = 100, with *K* = 10 as a sensitivity check). All rewards were divided by *V*. This rescaling does not change the optimal policy and keeps the value loss from dominating the clipped PPO update. Contact with a harmless object after takeoff, a rare artefact of the scripted flight path, kept the original penalty and was not counted as death.

### Learned takeoff probability and greedy evaluation

To see what each learner had learned, we ran the first 20 of the reflex’s encounters without taking off and recorded the policy’s takeoff probability at every 10 ms step. The background probability is the mean over steps without a visible object. The peak is the highest probability while the object was visible, taken as the median over encounters. We called a learner reactive when its background probability was below 0.01 and its peak 0.99 or higher. For the greedy evaluation, each trained learner chose the more probable action at every step on the same 300 encounters as the reflex (random seeds 4242 to 4541).

### Lifetime fitness

We scored strategies by the expected food over a life of *L* encounters, *W*(*L*) = Σ*_t_ S_t−1_ g_t_*, where *S_t_* is the probability of surviving the first *t* encounters and *g_t_* = *V* · P(survive) − *c_B_* · P(take off and survive) is the expected gain of encounter *t*. Here *c_B_* is the meal loss of a false alarm, measured as *V* minus the mean return of reflex takeoffs on harmless objects. We report *W* in meals (*W*/*V*). Death was counted only on striking objects. For fixed policies (the reflex and the last 1000 training encounters of each learner) the per-encounter probabilities were constant. For a learner trained within its own life we used the local probabilities along its training record (moving window of 101 encounters). Because the first PPO update occurs after 2048 decision steps (roughly 120–240 encounters), this measure is identical for all learners at *L* = 100 and differs only for longer lives (Figure S1).

### State-dependent dynamic programme

Each threshold option was described by its measured probabilities per encounter (with half of the objects striking): death, takeoff and survival, and staying and survival. Energy was an integer from 0 to 50. In each encounter the fly spent 10 units, gained 20 units if it stayed and survived, and 20(1 − *b*) units, rounded, if it took off and survived. It died of starvation at 0 units. Backward induction over 100 encounters gave the threshold that maximised the probability of surviving to the end, for each energy level. The false alarm cost *b* was taken from the lifetime fitness analysis (*b* = max(0, *c_B_*/*V*)) and was extended to 0.70 to show the trend. Meal sizes of 15 and 30 units served as sensitivity checks.

### Whole-brain model

We used the leaky integrate-and-fire model of Shiu et al. (2024) on the FlyWire v783 connectome (138,639 neurons) with the published parameters (resting and reset potential −52 mV, threshold −45 mV, membrane time constant 20 ms, synaptic time constant 5 ms, refractory period 2.2 ms, synaptic delay 1.8 ms, weight 0.275 mV per synapse), simulated in Brian2 2.9.0 (Stimberg et al., 2019). Inputs were Poisson spike trains to the 32 sugar or 42 bitter gustatory receptor neurons and to the 210 LPLC2 neurons. The giant fibers were the two DNp01 neurons and MN9 the two CB0701 neurons. The saturating test used 100 Hz input and 20 trials of 1 s. The threshold test used LPLC2 rates of 3, 5, 7, 10, 15, 20 and 25 Hz, without sugar input or with sugar input at 100 Hz, and 12 trials of 200 ms per condition. For each trial we recorded the number of GF spikes (summed over both neurons) and the first spike time.

### Statistics

Learners were run with three seeds, and we report means and ranges. Spike counts and first spike times in the connectome model were compared with two-sided Mann–Whitney *U* tests, with Bonferroni correction for the seven input rates (α = .05/7). No other hypothesis tests were performed.

### Use of AI assistance

An AI assistant (Claude, Anthropic) was used for coding, analysis and drafting. The author checked all results and takes full responsibility for the content.

## Data and code availability

Simulation code, trained models and the result files used for all figures and tables are available at https://github.com/yildirimozal/fly-escape-reflex. The FlyWire v783 connectome and the brain model of Shiu et al. (2024) are publicly available from their original sources.

## Supplementary material

**Figure S1.**
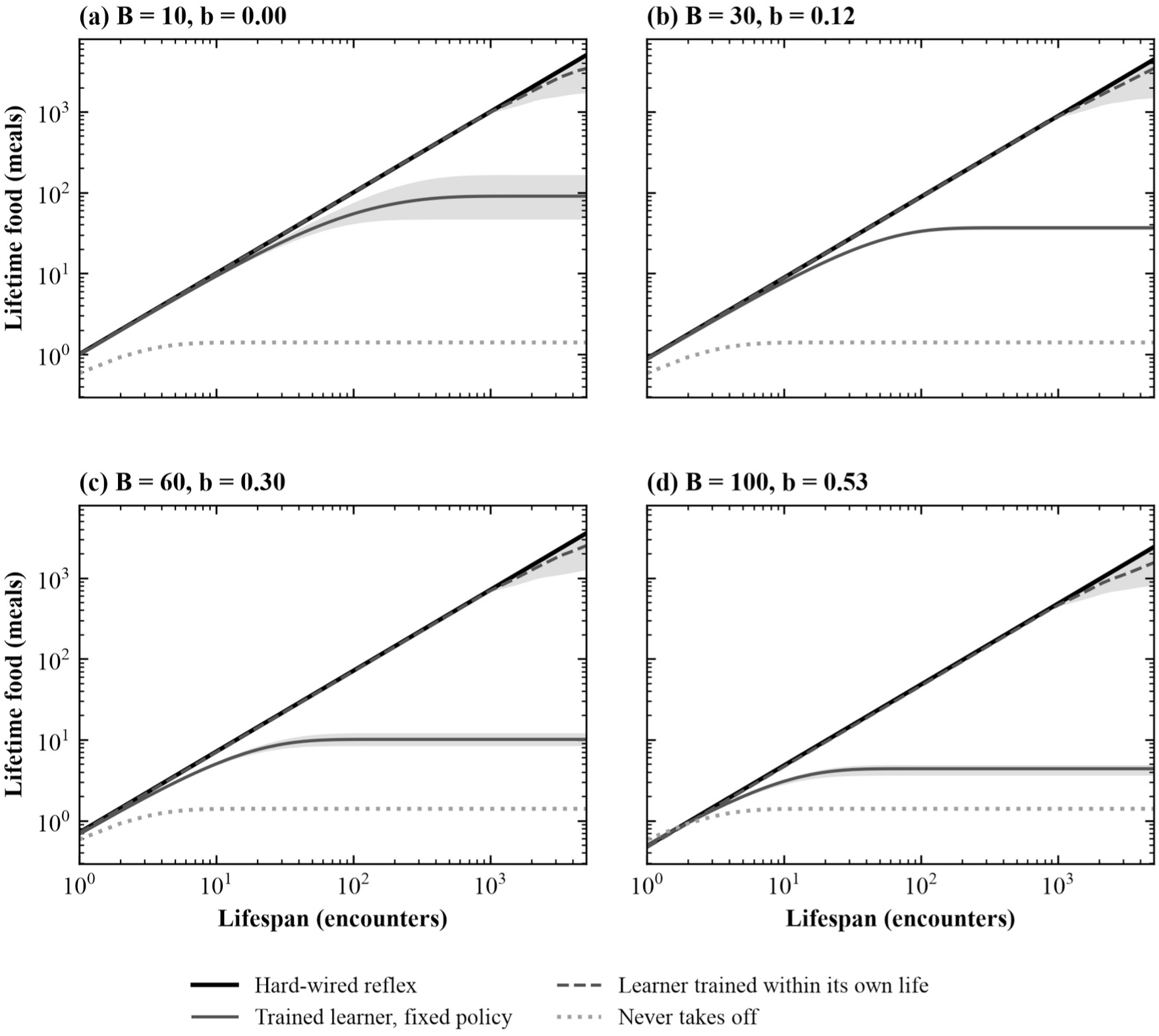
Lifetime food as a function of lifespan for the learner with a death price of about one meal. *Note.* Expected lifetime food (meals, log scale) against lifespan in encounters for four false alarm costs. Solid black: hard-wired reflex. Solid grey: trained learner with a fixed policy (last 1000 training encounters). Dashed grey: learner trained within its own life, using the local outcome probabilities along its training record. Shaded areas show the range over three seeds. Dotted: a fly that never takes off. The learners in this figure were trained with the original reward, in which capture cost about one meal.

**Table S1.** Learned takeoff probability and greedy evaluation of every trained learner.

| Learner | Back-ground | Peak | Rule | Food, stochastic | Greedy escape | Greedy false alarm | Food, greedy | Greedy, % of reflex |
|---|---|---|---|---|---|---|---|---|
| **Original reward (death ≈ 1 meal)** |  |  |  |  |  |  |  |  |
| *B* = 10, seed 1 | 0.003 | 0.594 | suppressed | 41.1 | 0.624 | 0.084 | 4.1 | 4 |
| *B* = 10, seed 2 | 0.001 | 0.956 | suppressed | 74.9 | 0.892 | 0.371 | 16.6 | 17 |
| *B* = 10, seed 3 | 0.009 | 0.779 | suppressed | 47.4 | 0.898 | 0.315 | 17.7 | 18 |
| *B* = 30, seed 1 | 0.001 | 0.866 | suppressed | 31.7 | 0.834 | 0.161 | 9.8 | 11 |
| *B* = 30, seed 2 | 0.000 | 0.945 | suppressed | 32.8 | 0.962 | 0.476 | 38.8 | 44 |
| *B* = 30, seed 3 | 0.000 | 0.930 | suppressed | 35.1 | 0.943 | 0.294 | 28.4 | 32 |
| *B* = 60, seed 1 | 0.000 | 0.242 | suppressed | 8.4 | 0.325 | 0.021 | 1.7 | 2 |
| *B* = 60, seed 2 | 0.000 | 0.619 | suppressed | 12.1 | 0.777 | 0.126 | 6.4 | 9 |
| *B* = 60, seed 3 | 0.001 | 0.095 | suppressed | 9.7 | 0.376 | 0.007 | 1.9 | 3 |
| *B* = 100, seed 1 | 0.000 | 0.148 | suppressed | 3.6 | 0.414 | 0.014 | 2.0 | 4 |
| *B* = 100, seed 2 | 0.000 | 0.185 | suppressed | 4.9 | 0.471 | 0.021 | 2.2 | 5 |
| *B* = 100, seed 3 | 0.000 | 0.595 | suppressed | 4.6 | 0.510 | 0.028 | 2.4 | 5 |
| **Death = 100 meals** |  |  |  |  |  |  |  |  |
| *B* = 10, seed 1 | 0.001 | 1.000 | reactive | 100.0 | 1.000 | 1.000 | 100.0 | 100 |
| *B* = 10, seed 2 | 0.066 | 0.231 | random | 100.0 | 0.382 | 0.629 | 2.1 | 2 |
| *B* = 10, seed 3 | 0.105 | 0.260 | random | 95.2 | 0.210 | 0.021 | 1.4 | 1 |
| *B* = 30, seed 1 | 0.118 | 0.261 | random | 83.9 | 0.427 | 0.350 | 2.2 | 2 |
| *B* = 30, seed 2 | 0.008 | 0.999 | reactive | 83.8 | 1.000 | 1.000 | 88.2 | 100 |
| *B* = 30, seed 3 | 0.118 | 0.460 | random | 79.8 | 0.478 | 0.483 | 2.5 | 3 |
| *B* = 60, seed 1 | 0.057 | 0.948 | random | 66.9 | 0.924 | 0.909 | 16.9 | 24 |
| *B* = 60, seed 2 | 0.038 | 0.317 | random | 66.9 | 0.459 | 0.622 | 2.0 | 3 |
| *B* = 60, seed 3 | 0.000 | 1.000 | reactive | 70.3 | 1.000 | 1.000 | 70.3 | 99 |
| *B* = 100, seed 1 | 0.000 | 0.999 | reactive | 42.3 | 1.000 | 1.000 | 46.5 | 97 |
| *B* = 100, seed 2 | 0.000 | 1.000 | reactive | 44.3 | 1.000 | 1.000 | 46.5 | 97 |
| *B* = 100, seed 3 | 0.003 | 0.994 | reactive | 46.5 | 0.987 | 0.930 | 35.1 | 73 |
| **Death = 10 meals** |  |  |  |  |  |  |  |  |
| *B* = 100, seed 1 | 0.000 | 1.000 | reactive | 36.8 | 0.994 | 0.860 | 42.5 | 88 |
| *B* = 100, seed 2 | 0.000 | 1.000 | reactive | 46.5 | 1.000 | 1.000 | 46.5 | 97 |
| *B* = 100, seed 3 | 0.000 | 1.000 | reactive | 38.3 | 1.000 | 0.965 | 47.4 | 99 |

*Note.* Background and peak are takeoff probabilities per 10 ms step of the learned (stochastic) policy without and with a visible object, measured on 20 encounters (see Methods). Reactive: background < 0.01 and peak ≥ 0.99. Random: background ≥ 0.01 (takeoff at random times). Suppressed: background < 0.01 and peak < 0.99 (takeoff often withheld while the object looms). Food is lifetime food for *L* = 100 encounters in meals. Stochastic: last 1000 training encounters. Greedy: the more probable action at every step, on the reflex's 300 encounters. Reflex lifetime food: 100.0 (*B* = 10), 88.5 (*B* = 30), 71.2 (*B* = 60), 48.1 (*B* = 100).

